# Automated Extraction of Pharmacokinetic Data from Published Concentration–Time Curve Graphs

**DOI:** 10.64898/2026.11.28.769914

**Authors:** Xinyi Xu, Nathan Engel, Oleg Kapeljushnik, Olivia Li, Julie Dumond, Alexander Tropsha, Mackenzie Cottrell, Marcello DeLuca

## Abstract

Pharmacokinetic (PK) and pharmacodynamic (PD) data are highly valuable in the development of new pharmacotherapies but expensive to measure. Accurate prediction of these properties using machine learning models can significantly expedite the earlier phases of drug development. Building such models requires high-quality pharmacokinetic data but much of this data is historically archived in graphical form, with no trivial path to collection, harmonization and machine learning readiness of this data. Here we present PEAK (Pharmacokinetic Extraction from Articles to Knowledgebase), a data science and feature engineering software tool that extracts, contextualizes, categorizes, and harmonizes PK data from graphs and stores it in tabular format in a database. PEAK collects respective figures from PK/PD papers and automatically categorizes them with large language models according to their contents using both captions and main texts of these publications. PEAK establishes species, drug, route of administration, dosage, then extracts tabulated data from relevant curves, and registers both units and values. The resulting structured data is stored in a database with provenance back to the original study, which greatly facilitates the downstream machine learning modeling. We have demonstrated the effectiveness of the PEAK platform on a pilot corpus of 153 open access published studies on tenofovir-containing regimens. Processing these sources with PEAK yielded 217 curve-level PK records, with a mean digitization accuracy of 95.1% for linear-scale and 87.3% for log-scale concentration–time curves (85.7% across all figure types). Our automated extraction results show strong agreement with literature-reported values for half-life, AUC, and Cmax (Pearson r > 0.93). PEAK software is open source, FAIR compliant, and CC0-licensed, enabling scientists to immediately use the acquired data for downstream ML applications with no licensing or access concerns.

## Introduction

Pharmacokinetic (PK) data describe the time course of therapeutic absorption, distribution, metabolism, and excretion (ADME), serving as a cornerstone of both drug discovery and clinical development. Recent advances in Computer-Aided Drug Design (CADD) have dramatically accelerated candidate generation [1, 2]; however, accurately predicting *in vivo* ADME properties remains a critical bottleneck in lead selection [3]. Collecting and integrating PK data are equally central to model-informed drug development, guiding dose optimization, drug-drug interaction risk assessment, precision dosing, and the quantification of inter-patient variability [4]. In particular, concentration-versus-time (CvT) curves underpin core pharmacometric frameworks, including physiologically based PK (PBPK) modeling, population PK [5], quantitative systems pharmacology (QSP) [6], and emerging machine learning-based tools, ranging from QSAR models of key PK endpoints [7] to models that predict PK directly from chemical structure [8]. Developing robust, generalizable computational models across these domains requires large, diverse, and well-curated PK corpora spanning multiple chemical series, study designs, populations, and species.

The primary bottleneck is not an absence of empirical measurements as decades of preclinical and clinical studies have generated an expansive literature, with recent bibliometric surveys identifying over 121,000 PubMed publications reporting *in vivo* PK parameters alone [9]. Instead, the challenge lies in data accessibility. Most published values remain trapped in unstructured narrative text, static figures, and scanned tables across disparate journals and supplementary files. Even large-scale table-mining pipelines applied to the open-access PK literature explicitly exclude tables that exist only as scanned images, restricting extraction to text-encoded tables in full-text XML [10]. Even when repositories make curated subsets available, non-standardized nomenclature, heterogeneous reporting practices, and narrow compound coverage [9] substantially impede cross-study harmonization and large-scale computational reuse [11].

Prior initiatives to liberate literature-bound PK data fall into three broad categories: manually curated repositories, Large Language Model (LLM)-based literature mining, and chart digitization algorithms. Yet each framework tackles only a fraction of the challenge. Curated databases such as PK-DB [12] and the HIV Pharmacology Data Repository [13] deliver high annotation fidelity but remain throughput-limited by manual curation. Recent LLM pipelines accelerate document triage and table extraction [14] yet bypass graphical concentration-time plots where the richest time-course information resides. Finally, specialized chart digitization tools capable of tracing curves from figures have not been paired with systematic, downstream non-compartmental analysis (NCA) or validated against independently reported numerical parameters in the source text [15–17]. To date, no automated system unites figure digitization, LLM-driven metadata extraction, and rigorous parameter validation into a unified, scalable workflow.

To address this gap, we introduce PEAK, an automated framework that pairs vision-based CvT figure digitization and automated NCA with LLM extraction to recover, standardize, and validate PK profiles directly from primary literature. The resulting machine-readable datasets are structured to integrate seamlessly into existing community repositories such as the HIV PDR [13] and to enable downstream use in pharmacometric modeling and ML-based prediction of molecular PK properties.

We evaluate PEAK on publications reporting tenofovir-containing antiretroviral regimens, targeting tenofovir (TFV), its prodrug tenofovir alafenamide (TAF), its active metabolite tenofovir diphosphate (TFV-DP), and the co-formulated agent emtricitabine (FTC). These compounds are supported by extensive published literature and thoroughly documented PK endpoints, providing an ideal testbed for end-to-end pipeline validation. Across a pilot corpus of 153 publications, PEAK yielded a final dataset of 217 curve-level PK records via automated figure digitization and NCA. Because curves were retained for every analyte reported in a source publication, the dataset also annotates co-administered, non-target analytes (e.g., zidovudine). Each record is linked to its resolved drug and analyte identity, dosing, species, and matrix. Below, we detail the pipeline architecture, evaluate the resulting dataset, and quantify the error modes introduced at each digitization and extraction step.

## Related Work

### Curated Pharmacokinetic Databases

Several curated repositories aggregate literature-derived PK data, yet existing resources face a clear trade-off between annotation depth, structural granularity, and curation throughput. PK-DB [12] provides rich, individual-level concentration-time profiles with clinical metadata, but remains restricted to narrow compound classes (e.g., hepatic test compounds, benzodiazepines, statins) due to its labor-intensive manual digitization and annotation workflow. Conversely, broader compilations such as the benchmark dataset by Lombardo et al. [18] cover a broad set of drug compounds; however, they provide only scalar summary parameters rather than full time-course curves, relying on manual extraction from drug labels and regulatory filings. Even recent efforts continue to encounter this throughput ceiling: for instance, while Cai et al. [19] successfully compiled an ML-ready human PK dataset from authoritative sources, their workflow still depended almost entirely on manual curation rather than an automated pipeline.

Within domain-specific contexts, the HIV Pharmacology Data Repository [13] exemplifies both the critical demand for structured PK data and the limits of purely manual curation. While HIV PDR establishes a valuable minimum information standard to address data fragmentation in the HIV literature (the same domain that motivates PEAK’s pilot demonstration), its authors explicitly acknowledge that populating such repositories still demands extensive literature mining and expert annotation. This highlights a fundamental gap in the field: establishing rigorous data standards does not, on its own, resolve the upstream extraction bottleneck.

### LLM-Based Text and Table Extraction

A parallel line of research leverages LLMs to accelerate PK literature mining, yet existing methods remain largely confined to text and tabular formats. A tool dubbed PKPDAI [9] employs a BioBERT classifier to triage PubMed articles reporting *in vivo* PK parameters, curating a repository of over 121,000 relevant publications. However, it operates purely at the document triage level, identifying relevant papers without parsing the underlying numerical data. Extending this framework, Smith et al. [10] combined supervised classification with GPT-4 refinement to locate specific tables containing *in vivo* PK metrics, though this approach likewise stops short of structured value extraction. More recently, a concurrent effort [14] demonstrated parameter extraction from complex tables using LLMs paired with hybrid similarity metrics, but its scope is strictly tabular and bypasses graphical data entirely. Similarly, HySim-LLM [20] highlights the parsing and standardization of heterogeneous PK literature as an open challenge in computational pharmacology, though its primary focus is orthogonal. Across these efforts, existing pipelines focus on text and tables and do not extract concentration-time profiles from graphical figures, even though time-course data are frequently available only as plots [12, 17, 21].

### Figure digitization approaches

Existing attempts to digitize concentration-time curves from published PK figures encounter distinct trade-offs across automation, precision, and rigorous downstream validation. Traditional semi-automated tools, such as those evaluated by Wojtyniak et al. [17], require laborious manual interaction for each figure. Even with human oversight, digitization errors remain non-negligible, with scaled median symmetric accuracy exceeding 5% for 85% of examined peak concentration values. Replacing manual workflows with zero-shot multimodal LLMs fails to resolve this accuracy gap. In a benchmark of eight MLLMs (including Claude and GPT architectures), Dilan-Pantojas et al. [22] observed that while table extraction reached approximately 90% accuracy, figure extraction languished between 45% and 58%, prompting the authors to recommend modular workflows over pure end-to-end vision models. This limitation directly motivates PEAK’s hybrid architecture, which pairs a vision-language model for panel segmentation and caption interpretation with a dedicated digitization tool (graph2table) for curve extraction, and uses LLMs for metadata extraction.

Other efforts use automated digitization primarily as a data-preparation step for downstream modeling. For example, Jia et al. [15] extracted human plasma concentration-time profiles across roughly 800 compounds using an LLM-based digitizer developed by Delineate Inc. [23], and used the resulting profiles (773 compounds after curation) as observed data to train and evaluate machine learning and hybrid ML–PBPK models of PK profiles. However, the auto-digitized data required manual checking to correct digitization errors (e.g., missed early time points, axis misalignment) and errors in dose, time, and concentration, and the accuracy of the digitizer itself was not reported. Moreover, AUC and Cmax computed from the digitized profiles were used as the ground truth for evaluating model predictions, without being checked against the PK parameters reported in the source publications, leaving digitization error unquantified. To date, no automated framework unites scalable figure extraction with transparent error quantification and validated PK parameter derivation. PEAK’s end-to-end benchmarking of curve-derived NCA parameters against independently published values provides, to our knowledge, an initial validation of this kind in computational PK curation.

### Cross-Domain Precedents for Automated Curve Digitization

Beyond pharmacokinetics, automated curve extraction pipelines have seen notable progress in adjacent domains. For example, SurvdigitizeR [16] extracts survival probabilities from Kaplan-Meier plots by pairing OCR-driven axis detection with k-medoids clustering to decouple overlapping trajectories, benchmarked against synthetic ground truth. In parallel, general-purpose chart digitizers from the broader computer vision community (e.g., ChartOCR [24], LineFormer [25], LineEX [26]) achieve high extraction accuracy on synthetic and digital-native benchmarks such as ExcelChart400K [24]. Related chart question-answering benchmarks such as ChartQA [27] and PlotQA [28] likewise focus on general-purpose charts rather than scientific measurement fidelity. Nevertheless, these models remain largely unvalidated against the domain-specific complexities of real-world PK literature, including logarithmic coordinate systems, dense error bars, multi-series overlapping dose groups, and degradation artifacts common in legacy scientific scans. PEAK addresses this gap by combining vision-language-model panel segmentation and a dedicated digitization tool with LLM-based caption interpretation, and by computing NCA parameters for 217 curves and benchmarking a matched subset against independently published values.

## Methods

### Overview

Open-access PDFs were converted into curve-level PK records through the steps shown in Figure 1. The pipeline was demonstrated on a pilot corpus of 153 publications on tenofovir-related analytes, a subset of the open PK literature, selected as described below. Steps that involved manual curation are marked in Figure 1.

**Figure 1.**
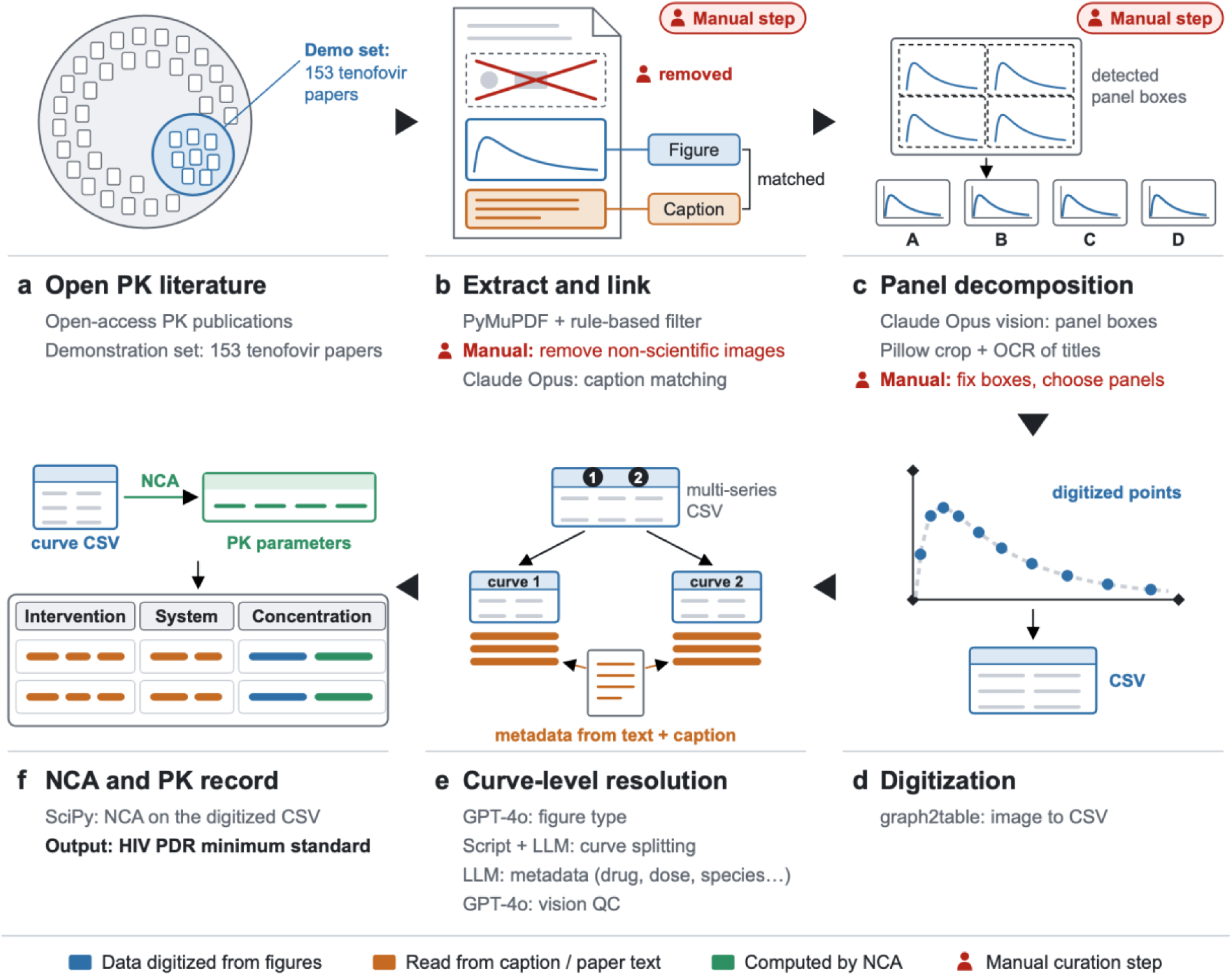
The PEAK pipeline. (a) Open PK literature: open-access PK publications form the source corpus; a set of 153 tenofovir papers was used to demonstrate the pipeline. (b) Extract and link: images are extracted from PDFs, non-scientific images are removed by rule-based filtering and manual review, and each retained figure is matched to its caption. (c) Panel decomposition: composite figures are split into individual panels, with panel boxes manually corrected where needed, and the original caption is split and assigned to each panel. (d) Digitization: each panel image is converted to data in CSV formats. (e) Curve-level resolution: data in CSV format classified by figure type, multi-series CSVs are split into individual curves, and each curve is annotated with drug, analyte, dose, species, route, and matrix from the paper text and caption; curves are then checked against the source figure by a vision model. (f) NCA and PK record: PK parameters are computed from the digitized concentration–time data, and records are mapped to the HIV PDR minimum information standard (Intervention, System, Concentration). Arrows indicate the order of steps (left to right in the top row, right to left in the bottom row). Data sources and manual curation steps are indicated by the key.

### Literature search and corpus selection

A PubMed literature search was conducted to identify publications reporting tenofovir PK measurements in HIV-related publications, suitable for demonstrating the PEAK pipeline. The search query combined title-restricted terms for pharmacokinetics and for tenofovir and its related prodrugs, metabolites, and formulations with all-field terms for HIV/AIDS, while excluding meta-analyses, reviews, and systematic reviews. The search returned 213 results in November 2024. EndNote (Clarivate, Philadelphia, PA, USA) was used to retrieve full-text PDFs of 153 open-access publications, which ultimately comprised the pilot corpus used for PEAK pipeline demonstration described in this work.

The full PubMed search term was:

> (((((pharmacokinetics[Title]) OR (pharmacokinetic[Title])) OR (PK[Title])) AND ((((HIV) OR (human immunodeficiency virus)) OR (AIDS)) OR (acquired immunodeficiency syndrome))) AND ((((((((((((tenofovir[Title]) OR (tenofovir disoproxil fumarate[Title])) OR (TDF[Title])) OR (TFV[Title])) OR (tenofovir alafenamide[Title])) OR (TAF[Title])) OR (PMPA[Title]))) OR (tenofovir diphosphate[Title])) OR (Descovy[Title])) OR (Truvada[Title])) OR (Viread[Title])) OR (phosphonomethoxy[Title])) NOT ((meta analysis[Publication Type]) OR (((Review[Publication Type]) OR (systematic review[Publication Type]))))

### Extraction and linking

Images were extracted page by page from each PDF using PyMuPDF [29] and saved to per-PMID directories. For each image, the first 16 hexadecimal characters of the SHA-256 hash of the image file, together with page number, pixel dimensions, colour space and bits per component, were recorded in an image manifest. A rule-based filter then removed images with a side shorter than 100 px, an aspect ratio above 6, near-uniform grey levels (blank images), or a hash recurring in at least three papers or at least five times overall (journal and institutional logos); images with less frequent hash repeats were retained. The remaining images were reviewed manually, and 40 non-scientific images were removed. Plain text was extracted from each PDF and parsed by Claude (claude-opus-4 series, Anthropic) [30] with a JSON-only output constraint to produce a structured caption dictionary. Each image was shown to the same model together with all candidate captions from its paper, and the best match was written to a per-PMID captions.csv.

### Panel decomposition

Composite figures were classified by Claude (claude-opus-4 series) [30] as single- or multi-panel. For multi-panel figures, the same vision-language model predicted normalized bounding box coordinates ([0,1] range) and panel labels as structured JSON output, without a separate computer-vision detection step. Bounding boxes for 30 figures were corrected manually. A Python script then scaled the coordinates to pixel dimensions and cropped each panel with Pillow [31], saving the panels as separate image files. Panel titles were read by OCR (Tesseract) [32], with a second Claude Vision call [30] as fallback when confidence fell below 0.70. For each sub-panel, a Python script then added a caption record of the form “Figure N Panel X: [panel title]. [parent caption]”, combining the figure number, panel label and title with the caption of the parent figure; where no title was read, the parent caption was used unchanged. For each composite figure, either the full figure or its sub-panels were retained, so that no curve was submitted twice, and images without concentration–time curves were removed.

### Digitization

The retained images (543) were submitted to the graph2table API [33], which returned one CSV of extracted data points for each image. Digitization accuracy is reported in Results (Figure 3).

### Curve-level resolution

Digitized CSVs were classified by GPT-4o (OpenAI) [34] as valid concentration–time series or other figure types (scatter plot, correlation plot, other), and only the former were retained. CSVs containing more than one series, either as separate columns or as separate sub-panels of a composite figure, were split into individual curves by a Python script, and the splits were reviewed by Claude Haiku 4.5 (claude-haiku-4-5) [35]. For each curve, drug, analyte, dose, species, route and matrix were extracted from the paper text and figure caption by Claude Sonnet 4 [30]. Panel-to-analyte correspondence for multi-panel figures was resolved by pattern-matching the figure caption (e.g., “(A) drug name (abbreviation)”), and for single-panel figures column headers were matched against the candidate dose, matrix and species values. The administered compound (Drug) was distinguished from the measured compound (Analyte) using a curated prodrug-to-analyte mapping [36, 37] (e.g., tenofovir disoproxil fumarate/alafenamide → tenofovir). Curves were excluded if drug, analyte, or dose could not be resolved. In parallel, GPT-4o Vision [34] compared every digitized figure with its CSV to flag serious structural errors (Results, Automated Structural QC); flags were recorded but no figure was removed at this stage. After curve-level resolution, curves originating from flagged figures were removed. Curves were retained for every analyte reported in a source publication, including co-administered, non-target analytes.

### NCA and PK record

NCA [38] was performed in Python (scipy) [39] on each remaining curve. AUC₀_–last_ was computed by the linear trapezoidal method; AUC_0–∞_ was estimated by extrapolation using the terminal elimination rate constant (*ke*), derived from log-linear regression over the last five terminal time points; and terminal half-life (*t*1/2) was calculated as ln(2)/ *ke*. Cmax, Tmax and Clast were read directly from the digitized data. For individual-subject profiles, the mean was computed prior to NCA. Calculated parameters, column names and formulae are summarized in **Table 1**. Records were then mapped to the three categories of the HIV PDR minimum information standard [13]: Intervention (drug, dose, route), System (species, matrix) and Concentration (analyte and concentration–time data). The 217 resulting records can be imported into the repository without further schema mapping.

**Table 1.** Non-compartmental analysis parameters calculated from digitized concentration–time curves.

| **Parameter** | **Column name** | **Formula / Method** |
|---|---|---|
| Cmax | calc_cmax | Directly observed maximum concentration |
| Tmax | calc_tmax | Time at observed maximum concentration |
| Clast | calc_clast | Last observed concentration |
| AUC<sub>0–last</sub> | calc_auc_0_last | Linear trapezoidal rule:<br>$\frac{\sum_{i=1}^{n-1} ((t_{i+1} - t_i)(C_i + C_{i+1}))}{2}$ |
| *ke* | calc_ke | Negative slope of log-linear regression on last 5 terminal points |
| *t*1/2 | calc_t_half | ln(2)/ *ke* |
| R<sup>2</sup> | calc_t_half_r_squared | Goodness-of-fit of terminal phase regression |
| AUC<sub>0–∞</sub> | calc_auc_0_inf | AUC<sub>0–last</sub> + Clast/ *ke* |
| %Extrap | calc_auc_extrap_pct | (Clast/ *ke*)/AUC<sub>0–∞</sub> × 100 |
| Quality flag | calc_t_half_quality | R<sup>2</sup>-based reliability classification (R<sup>2</sup> < 0.8 = unreliable) |
| Points used | calc_t_half_n_points | Number of terminal phase points in regression |

## Results

Figure 2 traces the 153 publications through the pipeline, counted in images, CSV files and curves (one CSV can contain several curves). PyMuPDF [29] extracted 7,462 images, of which the rule-based filter retained 424 (94.3% removed), and manual review removed a further 40 non-scientific images. After panel decomposition, selection of either each composite figure or its sub-panels, and removal of images without curves, 543 images were submitted for digitization, and graph2table [33] returned a CSV for each. GPT-4o [40] classified 302 of the 543 CSVs (55.6%) as concentration–time series, and the other 241 (44.4%) were other plot types. Splitting the 302 CSVs into individual series yielded 469 curves. Drug and analyte were resolved for 220 of these curves (46.9%), and the remaining 249 (53.1%) were excluded. Of the 543 digitized figures, 22 were flagged by structural QC; one of these (three curves) overlapped with the resolved curves and was removed, leaving 217 curve-level PK records. Excluding one-time development, processing the 153 publications required approximately 5 h of hands-on manual curation, compared with an estimated 77 h for fully manual extraction (assuming 30 min per publication), a reduction of up to 15-fold. The 217 curves originated from 27 of the 153 publications (17.6%), contributing a median of 4 curves per publication (mean 8.0; range 1–32); the four most productive publications accounted for 50.2% of all curves.

**Figure 2.**
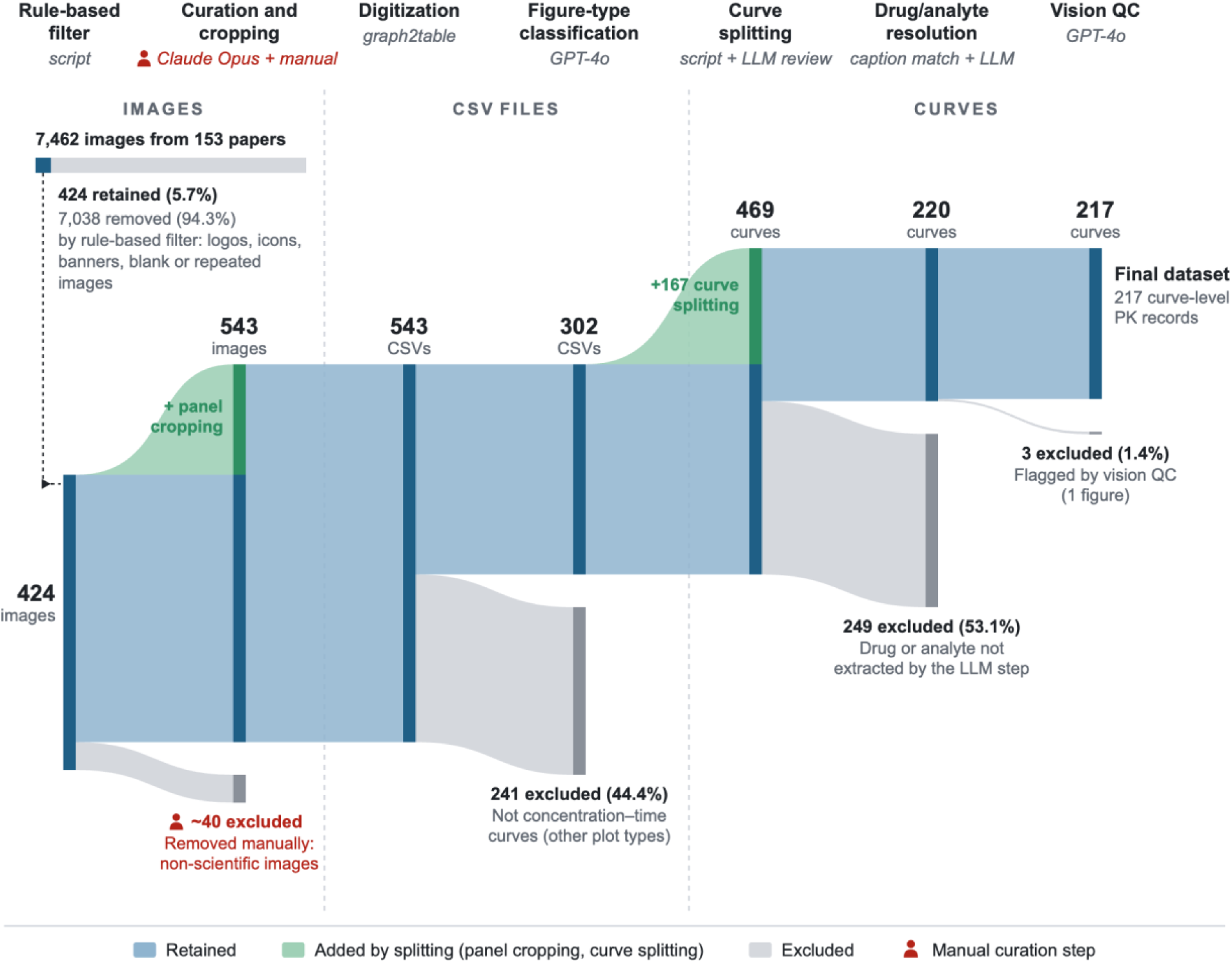
Attrition from extracted images to the final dataset. Flows show the number of images (left), CSV files (middle) and curves (right) retained at each step, with executors indicated per step. Grey bands mark excluded items and green bands mark items added by panel cropping and curve splitting. Person icons mark steps with manual curation. Image counts after panel decomposition are net of added sub-panels and removed images.

To assess how well the pipeline triaged publications, we manually reviewed 20 randomly selected publications from the 126 that yielded no curves and 20 of the 27 that yielded curves. Of the 20 publications without extracted curves, 4 (20%) contained no CvT data, and 16 (80%) contained CvT curves that the pipeline did not retain: in 8, dose or route could not be resolved; in 4, the figure was misclassified as a non-CvT plot; and in 4, curve splitting was low-confidence. Of the 20 publications with extracted curves, 14 (70%) were captured completely; of the remaining 6, 4 lacked resolvable dosing information and 2 had only some panels of a multi-panel figure processed.

### Digitization Accuracy

To assess the accuracy of automated figure digitization, a random sample of 32 figures was drawn from the 543 successfully digitized outputs, stratified across five chart categories identified in the dataset: linear-scale concentration-time curves (n = 8, plotted on a linear y-axis with standard error bars, the conventional format for mean serum/plasma concentration profiles), log-scale concentration-time curves (n = 7, plotted with a logarithmic y-axis to visualize wide dynamic ranges across the elimination phase), box-and-whisker plots (n = 6, comparing parameter distributions, e.g., AUC across treatment groups), paired/longitudinal concentration comparisons (n = 4, individual-subject values connected across time points or conditions), and distribution histograms (n = 7). Each of the 32 sampled figures was manually verified by a single annotator, who compared the machine-extracted values against the values read directly from the original figure. Extraction accuracy of each figure was quantified using a custom scale-aware metric that normalizes the absolute error by the maximum y-axis value of the figure, Y_max (Eq. 1). Mean accuracy for each chart type was calculated as the average accuracy of the figures in that type, and overall accuracy as the average of the five chart-type means.

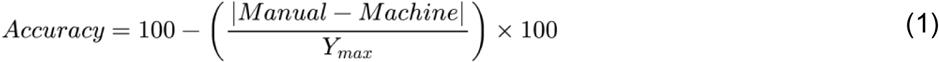

The overall mean accuracy across the 32-figure validation sample was 85.7%, with 59.4% of figures achieving perfect extraction (100% accuracy) and 68.8% achieving excellent extraction (≥95% accuracy). Performance by chart type is summarized in Figure 3. Linear-scale figures achieved the highest mean accuracy (95.1%, range 81.7–100%), followed by box-and-whisker plots (93.8%, range 75.7–100%), log-scale figures (87.3%, range 26.9–100%), and paired/longitudinal comparisons (83.3%, range 33.3–100%). Distribution histograms showed the lowest mean accuracy (69.0%, range 0–100%), attributable to variable bar spacing and overlapping annotations in this figure type. Linear-scale concentration–time curves achieved the highest accuracy among all categories, whereas log-scale curves were less accurate; NCA parameters derived from log-scale figures, particularly AUC, should therefore be interpreted with greater caution (see Cross-validation and Limitations).

**Figure 3.**
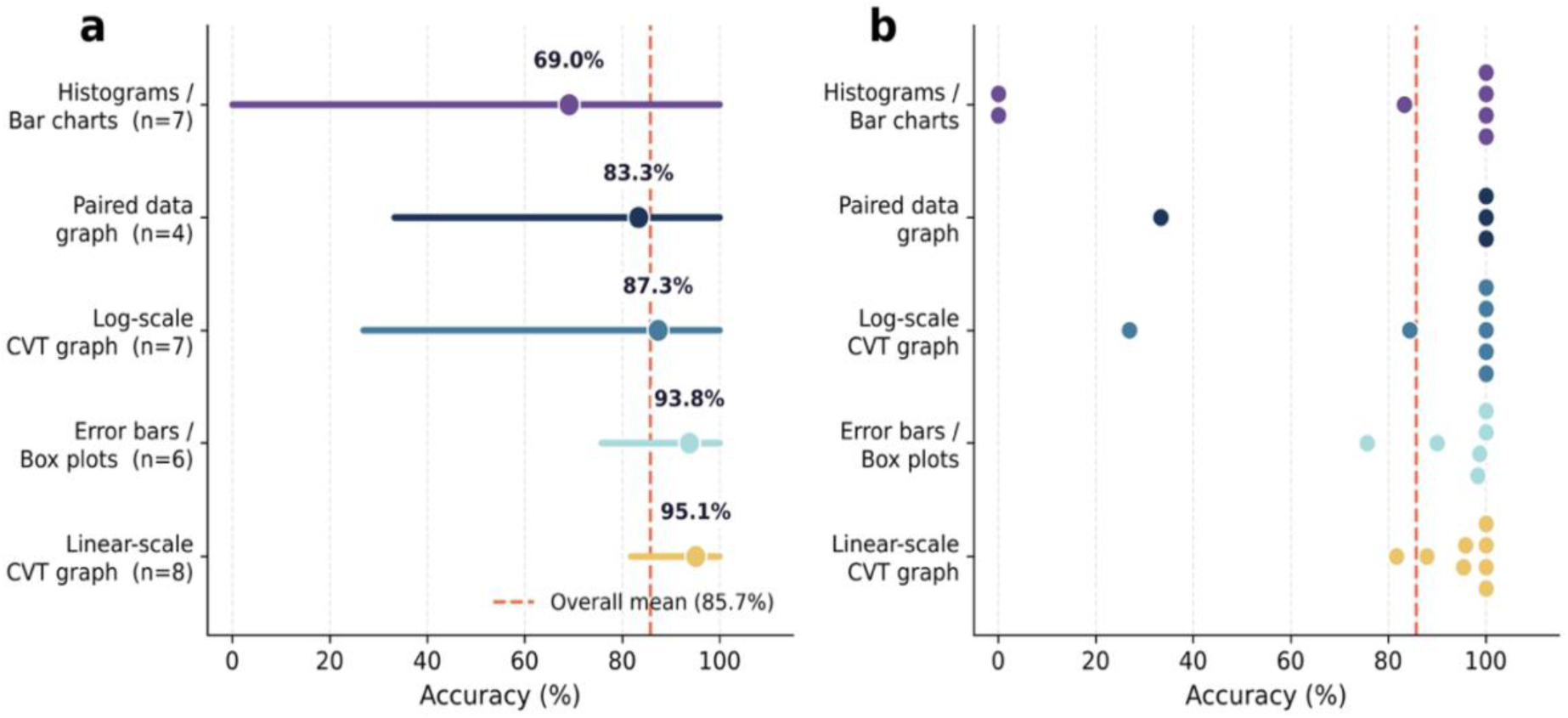
Digitization accuracy (per Eq. 1) of the graph2table API across chart types. Accuracy of each figure was calculated per Eq. 1 by normalizing the absolute error between manually and machine-extracted values to the maximum y-axis value of that figure (Y_max). For box plots, accuracy is a weighted score (median 60%, Q1/Q3 25%, whiskers 10%, outliers 5%). **(a)** Mean accuracy (filled circle) and range (horizontal line) for each chart type, calculated as the average of the individual figure accuracies within that type (n indicated). **(b)** Individual accuracy scores for all 32 figures, grouped by chart type. The dashed red line indicates the overall mean accuracy (85.7%), calculated as the average of the five chart-type means.

### Automated Structural QC

To complement manual validation, an independent automated structural quality control (QC) check was applied to all 543 digitized CSVs, before data-type classification. Each figure image was submitted alongside its corresponding CSV to GPT-4o Vision [40], which was prompted to identify serious structural errors only—specifically, missing data series, incorrect merging of sub-figures into a single CSV with erroneous column headers, values with a grossly incorrect order of magnitude, or a fundamental mismatch between the figure structure and the extracted CSV. Minor numerical imprecision and individual missing data points were explicitly excluded from the flagging criteria. A lenient threshold was applied, with the model instructed to default to PASS when uncertain, such that only figures with clear, unambiguous structural errors would be flagged. Of the 543 CSVs processed, 22 were flagged (4.1% flag rate). Flagging did not remove figures at this stage. After curve-level resolution, the 22 flagged figures were cross-referenced against the resolved curves, and curves from flagged figures were removed (one figure, three curves).

### Cross-validation of Calculated and Literature-Reported PK Parameters

To assess the consistency, calculated PK parameters were matched against literature-reported values using a five-step strict matching pipeline designed to avoid spurious matches.

Step 1: PMID overlap. Only papers present in both datasets were retained, based on exact PMID matching.

Step 2: Drug standardization and compartment filtering. Drug names were standardized to canonical forms (e.g., TAF, TFV, TFV-DP, ZDV, ZDV-TP). As an additional safeguard, calculated records nominally labeled as a parent plasma drug but exhibiting an implausible terminal half-life (>100 h) were flagged as likely mislabeled intracellular-metabolite curves and excluded.

Step 3: Dose extraction. Doses were parsed from a value unambiguously followed by a recognized unit (mg or mg/kg); ambiguous strings (e.g., sample IDs, qualitative group labels) were rejected rather than guessed. Where the primary dose field yielded no match, figure captions were parsed as an automated fallback and accepted only when they contained a single unambiguous dose value.

Step 4: Exact matching. Records were matched on exact PMID, standardized drug, and dose within a tolerance of ±1 mg, sufficient only to absorb floating-point rounding rather than to merge distinct dose cohorts.

Step 5: Dosing-day disambiguation. Where literature contained multiple candidate records for the same PMID, drug, and dose (distinguished only by dosing day), an exact dosing-day match was required. Pairs that remained ambiguous after this step, or for which the literature record contained no PK value to compare against, were dropped.

This pipeline yielded 16 matched pairs in which at least one PK parameter (half-life, Tmax, AUC, or Cmax) could be both calculated from the digitized concentration–time curve and compared with a literature-reported value, spanning three papers [41–43], two species (rat and human), and three drugs (tenofovir, TAF, and zidovudine, the last from a tenofovir–zidovudine co-administration study [42]). Literature-reported values were available for AUC in all 16 pairs and for half-life, Cmax and Tmax in 14 pairs, because literature values were missing for some TAF pairs.

Pearson correlation between calculated and literature-reported values was strong for t½ (r = 0.94, n = 14, p = 6.65×10⁻⁷), AUC (r = 0.991, n = 16, p = 1.41×10⁻¹³), and Cmax (r = 0.993, n = 14, p = 2.29×10⁻¹²), with points clustering closely along the identity line (Figure 4). Correlations for AUC and Cmax were computed on log10-transformed values, and those for t½ and Tmax on untransformed values.

**Figure 4.**
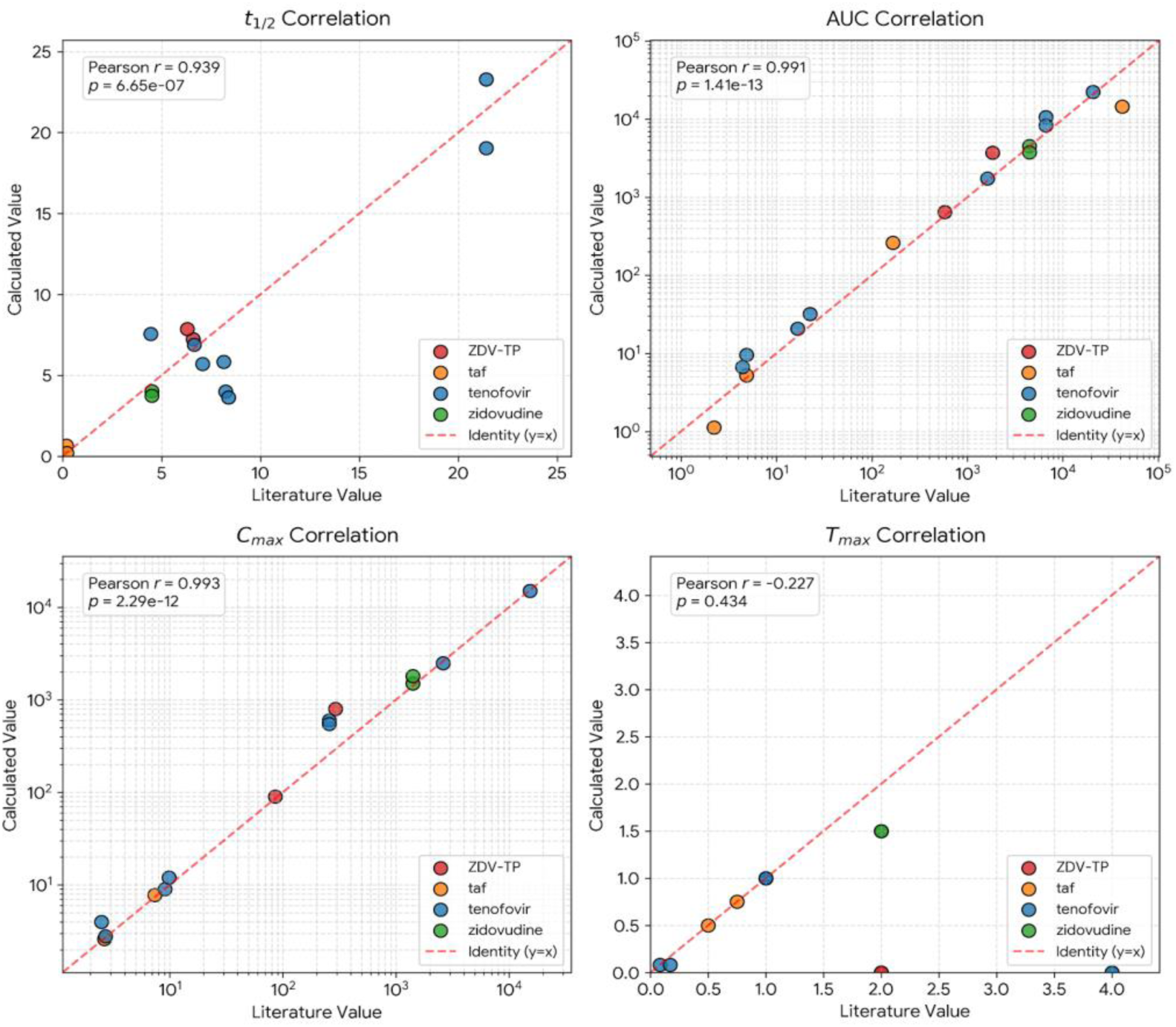
Cross-validation of NCA-calculated pharmacokinetic parameters against literature-reported values. Each point is one matched pair; colors indicate drug or analyte, and the dashed line is the line of identity. (a) Terminal half-life (h; n = 14). (b) AUC (n = 16). (c) Cmax (n = 14). (d) Tmax (h; n = 14). AUC and Cmax are plotted and correlated on log10-transformed values, in the units reported by each source publication; t½ and Tmax are untransformed. Pearson r and p are shown in each panel.

Systematic underestimation of AUC by the calculated dataset relative to literature-reported values was observed for several pairs, attributable to the known compression artifact of log-scale digitization, in which steep early concentration rises are inadequately captured, and to the absence of back-extrapolated C₀ in the NCA implementation. These limitations are noted in the dataset and discussed further in the Limitations section.

Tmax showed no significant correlation (r = −0.227, n = 14, p = 0.434), consistent with the known limitations of digitizing Tmax from concentration–time figures: Tmax is a discrete read-off value sensitive to sampling schedule, and its recovery from figures spanning a wide time range is disproportionately affected by compression of early time points near the y-axis origin. For example, all four discrepant pairs came from Chen et al. [42] (PMID 23187888), and in all four the calculated Tmax was 0 h, the first digitized time point: two tenofovir pairs (literature Tmax 4 h) and two ZDV-TP pairs (literature 2 h); pairs with identical values overlap in Figure 4. For tenofovir, the figure spans more than 150 h, and the 0-h Tmax reflects the limited pixel resolution near the y-axis under such compression; for ZDV-TP, the highest digitized concentration fell at the 0-h point. Because a Tmax of 0 h is not interpretable after oral dosing, we performed a sensitivity analysis excluding these pairs; the remaining pairs showed a strong correlation (r = 0.969, n = 10, p < 0.001).

Several matched pairs also revealed systematic sources of divergence attributable to differences in calculation methodology rather than to errors in the underlying digitized data. First, calculated t½ values were shorter than literature-reported values for two matched pairs from a study reporting biphasic elimination following IV bolus administration (Jiang et al. [43], PMID 32315746; tenofovir 4 mg/kg: 3.99 vs. 8.23 h; 40 mg/kg: 3.64 vs. 8.38 h). The source publication derived t½ using an adaptively selected terminal log-linear window, whereas the present pipeline applies a fixed 5-point terminal-phase window; on sparsely sampled, biphasic curves, this fixed window can include data points from the distribution phase, steepening the regression slope and underestimating t½.

Second, calculated AUC values were lower than literature-reported values for the same study’s TAF measurements (4 mg/kg: 1.13 vs. 2.22 ng·h/mL; 40 mg/kg: 14,491 vs. 41,813 ng·h/mL). This dose non-proportionality is present in the source data, in which plasma TAF was rapidly depleted at 4 mg/kg [43]. After IV bolus dosing with rapid initial decline, a substantial fraction of AUC lies before the first sampled time point. The source publication back-extrapolated C₀ (723,994 ng/mL) from the initial decline, as is standard for IV bolus NCA; log-linear extrapolation of the first two measured concentrations (140,000 and 30,000 ng/mL at 0.083 and 0.167 h) gives a similar value (≈650,000 ng/mL). The PEAK NCA does not back-extrapolate C₀ and therefore omits this initial segment. Back-extrapolating along the terminal-phase slope closed the gap only partially (to 2.08 and 21,939 ng·h/mL), because this slope is much shallower than the initial decline; initial-phase back-extrapolation will be adopted in future versions.

Finally, one Cmax comparison from Chen et al. [42] (PBMC ZDV-TP) showed a large discrepancy between the calculated (800 fmol/million) and literature-reported (291.9 fmol/million) values. Manual verification of the source figure confirmed a peak concentration of approximately 750 fmol/million, consistent with the calculated value. We note that the reported 95% confidence interval for the literature value (235.7–3179.8) is markedly asymmetric relative to its point estimate, suggesting a possible reporting inconsistency in the source publication rather than a digitization error in the present dataset. More broadly, several additional Cmax and AUC comparisons showed moderate divergence attributable to the reduced pixel resolution of log-scale axes in the high-concentration region near the curve peak, consistent with the lower digitization accuracy observed for log-scale figures in the manual validation sample (Figure 3).

### Standardization and Deposition into the HIV PDR

To demonstrate the utility of the extracted data, we integrated the curve-level records into the HIV Pharmacology Data Repository (HIV PDR), a web-based open repository for preclinical and clinical PK data [13]. To match the repository’s minimum information standard [13], we aligned the study metadata extracted from each paper with the digitized concentration–time data and organized them into three categories: System (species and sampling matrix); Intervention (drug, dose, and route of administration, together with the time axis of each curve); and Concentration (analyte and its unit, together with the concentration axis of each curve). For mandatory fields that were missing, we used explicit placeholders (−1 for numerical values such as LLOQ; “N/A” for categorical values such as dosing frequency) so that missing entries remain distinguishable from real values, and so that records with incomplete core descriptors can be identified and prioritized for review automatically, without inspecting each source paper. The resulting 217 curve-level records were deposited into a dedicated table in the HIV PDR. NCA-derived parameters were deposited alongside the digitized concentration-time data, including for records in which calculated values diverged from literature-reported values. Because agreement could be assessed for only 16 pairs, no records were excluded on this basis; instead, users should interpret derived parameters, particularly AUC from log-scale figures, in light of the limitations described in the Discussion, and can recompute them from the deposited concentration-time data. The code and data are available as described in the Data and Code availability statements.

## Discussion

PEAK provides a scalable answer to a persistent structural gap in computational PK: while quantitative methods for PK prediction, from population PK and QSP to ML-driven structure-to-PK models, continue to mature, their generalizability remains bounded by the size, diversity, and curation quality of available training data, most of which remains locked in figures and tables across the primary literature. By integrating figure digitization, LLM-driven metadata extraction, and NCA into a single automated pipeline, PEAK converts this literature-bound information into structured, curve-level PK records in a scalable manner, with strong agreement for half-life, AUC, and Cmax against literature-reported values in a cross-validation subset (Results). This capability opens two complementary directions: expanding the volume and diversity of machine-readable PK data available for downstream modeling and prediction tasks, as well as for quality control of the published PK literature, and surfacing systematic error modes, arising from figure compression, sparse early-time sampling, and methodological divergences from source studies, that inform how such automatically extracted data should be used. We discuss both in turn below.

### Potential Applications

The ability of this pipeline to automate the extraction of curve-level PK data from the literature into curated PK data could support various downstream applications such as structure-based PK prediction, population PK (PopPK) modeling and model-based meta-analysis (MBMA), interspecies extrapolation, and integration of PK into biomedical knowledge graphs [44, 45]. Structure-based PK prediction maps molecular structures to PK properties to facilitate *in silico* candidate triage but has been limited by scarce training data or manual digitization [46]. By linking compound structures and identifiers to curated PK parameters and CvT profiles, PEAK provides a scalable data resource for training predictive models, including PBPK-constrained neural networks that require individual-level CvT data [47–49]. Traditional PopPK modeling characterizes interpatient PK variability using individual-level data [50, 51] whereas MBMA can leverage summary-level or aggregated data [52–54], with recent work demonstrating the feasibility of fitting PopPK models beyond individual-level data [55]. PEAK currently digitizes both summary-level and individual-subject profiles but averages individual profiles before NCA and does not yet label records by data level; retaining individual profiles as separate, labeled records would make the output directly usable for PopPK as well as MBMA. PEAK may also support interspecies PK extrapolation, which is fundamental for first-in-human dose prediction [56, 57] and increasingly incorporates machine learning approaches alongside traditional allometric scaling [58, 59]. By systematically capturing species and other metadata alongside PK parameters, PEAK provides structured data for cross-species modeling. Additionally, PEAK can integrate curated PK data with resources such as MeDIC [60], a drug-centric biomedical knowledge graph, enabling cross-compound queries based on PK properties, species, and administration routes [61–63].

PEAK may also support quality control of published PK literature by flagging potential reporting errors. As previously described, manual review of a discrepancy between a reported and calculated Cmax value suggested an error in the source publication rather than the extraction pipeline [42], highlighting the potential for PEAK to serve as not only an extraction tool but as a quality-control layer for the greater PK literature. PEAK also enables assessment of consistency across publications. Because each curve is annotated with standardized metadata, curves from independent studies under equivalent conditions can be compared directly, helping to quantify between-study variability and flag inconsistent reports. More broadly, the approach of PEAK could extend far beyond pharmacokinetics, as valuable experimental data remain buried in unstructured text, tables, and figures across disciplines [64]. The domain-agnostic architecture of PEAK (combining vision-based figure digitization, LLM-driven parsing into typed schemas, and strict provenance tracking) offers a blueprint for automated data curation across fields. However, while these applications highlight the utility of automated extraction, their real-world impact is bounded by the precision of the underlying pipeline. The following sections detail key technical constraints identified during validation, providing context for the current corpus and defining target areas for future architectural improvements.

### Limitations

#### Underestimation of t½ in Biphasic Curves

Our current NCA pipeline estimates the terminal elimination rate constant using a fixed window of the last 5 data points. For sparsely sampled curves such as those showing biphasic elimination after an IV bolus, this fixed window often encroaches on the distribution phase. Consequently, the regression slope steepens, leading to underestimated t½ values (as observed in Jiang et al. [43] during cross-validation). Dynamically selecting terminal time points based on the curve’s profile, rather than relying on a static count, will be an essential refinement for future iterations.

#### Discrepancies in Calculated and Reported AUC

Differences in the AUC calculation method may limit comparability with literature-reported values. We used a linear trapezoidal method, which typically underestimates AUC during periods of increasing concentrations and overestimates it during decreasing concentrations, relative to other methods such as logarithmic trapezoidal sum as used by Jiang et al. [43]. Because IV bolus profiles lack an absorption phase, the linear method would be expected to overestimate, not underestimate, AUC relative to the logarithmic method. The underestimation observed for Jiang et al. [43] is therefore more likely explained by the absence of C₀ back-extrapolation (Results).

#### Unstructured Dose Field Extraction

The dose field was captured as free text rather than via a structured, unit-typed prompt. Among concentration–time curve figures (n= 302), 41.4% contain a single parseable numeric dose, 50.3% are missing, and 8.3% require additional parsing due to combination regimens or non-standard dosage forms. In addition, curves labeled only by subject or cohort identifiers (e.g., “Cohort A”) were rejected during dose matching rather than assigned a guessed dose, although such labels are typically defined in the Methods text or study-design tables. Re-extraction with a prompt that separates numeric value from unit, combined with LLM-based mapping of subject and cohort labels to their doses from the full text, would recover many of these curves and make this field analysis-ready.

#### Distinguishing Observed from Simulated Data

The pipeline does not currently differentiate empirically measured concentration-time profiles from model-simulated or model-fitted outputs (e.g., PBPK predictions). Misclassifying *in silico* PK studies as genuine *in vivo* data represents a well-documented failure mode in literature mining; indeed, Gonzalez Hernandez et al. [9] identified this oversight as the primary source of false positives in their classifier. Implementing a dedicated classifier to distinguish empirical from simulated curves is a necessary next step as our corpus expands.

#### Multi-panel cropping precision

Bounding boxes predicted by Claude Vision for multi-panel figures often fell short of pixel-level accuracy when cropped using Pillow [31], frequently clipping vital elements like axis labels or data regions. In several instances, the crop cut through part of a legend or label (e.g., a dose value), leaving the parameter partially visible, yet unresolvable by our downstream extraction pipeline. Rather than keeping these curves with missing values or inferring the lost parameters, we opted to exclude them entirely. While this strict quality threshold prevented misinterpretation, it directly contributed to the loss of images during panel decomposition (Figure 2). Implementing a specialized layout-detection model or adding safety padding with verification would effectively minimize such losses in future work.

#### Schema Ambiguity in Combination-Dosing Curves

A subset of the digitized curves captures analyte kinetics under co-administration with a second compound. Because our current schema lacks a dedicated field for co-administered drugs, these interaction-driven PK shifts are currently indistinguishable from standard monotherapy. This ambiguity may compromise models trained on the dataset, especially when generalizing across single-agent and combination regimens. Explicitly encoding combination context is therefore a crucial step before using this data for predictive modeling.

#### Omission of LLOQ/BLQ Status

Because our extraction pipeline currently bypasses bioanalytical Methods sections, lower limit of quantification (LLOQ) and below limit of quantification (BLQ) statuses are not captured. As a result, measurements near or below assay sensitivity are indistinguishable from valid low-concentration data points. This ambiguity primarily risks skewing terminal-phase estimates (t½, AUC_0–∞_) for curves with late-stage concentrations floating near the LLOQ. Incorporating the bioanalytical methods into text extraction will be necessary to resolve these edge cases.

## Conclusions

We present PEAK, an automated pipeline that couples vision-based figure digitization, LLM-driven metadata extraction, and NCA to recover structured, curve-level pharmacokinetic data directly from primary literature. Applied to a pilot corpus of 153 open-access publications on tenofovir-related antiretroviral compounds, PEAK yielded 217 curve-level PK records with an overall digitization accuracy of 85.7% and strong agreement with literature-reported half-life, AUC, and Cmax values, while reducing hands-on curation time by up to 15-fold relative to manual extraction. Systematic discrepancies, including AUC underestimation in fast-clearance IV bolus curves and t½ underestimation in biphasic elimination profiles, were traced to specific, well-characterized limitations in the current NCA implementation rather than to failures of the extraction pipeline itself.

The tenofovir corpus serves here as a demonstration of the pipeline’s generalizability, with each stage, from panel decomposition through curve-level resolution, built to operate independently of compound class, species, or figure convention. The same architecture extends naturally to other therapeutic areas where concentration-time data remains locked in figures, and its core design, combining vision-based digitization, LLM-driven schema extraction, and provenance tracking, is applicable more broadly to scientific domains where quantitative measurements are reported graphically rather than in structured form. We plan to scale PEAK across the broader open-access PK literature, moving beyond the tenofovir pilot corpus to a substantially larger and more heterogeneous set of publications. Future work will also focus on adaptive terminal-phase selection for NCA, structured dose-unit extraction, and classifiers to distinguish empirical from simulated curves, each identified in this study as a concrete, addressable source of error. We also plan to extend PEAK to extraction of other types of scientific data published in the form of curves or trends, such as dose-response curves resulting from biological screening and often published as figures only.

## Declarations

### Ethics approval

Not applicable. This study is a secondary analysis of previously published literature and did not involve direct recruitment of human participants.

### Consent to participate

Not applicable.

### Consent to publish

Not applicable.

### Data availability

The 217 curve-level PK records generated in this study have been deposited in the HIV Pharmacology Data Repository (HIV PDR) [13] and are included in release v0.1.0 of the PEAK GitHub repository (https://github.com/Aria-x1/PEAK).

### Code availability

The PEAK pipeline code is openly available at https://github.com/Aria-x1/PEAK under a CC0 1.0 Universal license. The version used in this study is release v0.1.0.

### Author contributions

XX: Methodology; software; validation; formal analysis; investigation; data curation; visualization; writing – original draft; writing – review and editing; project administration.

NE: Investigation; writing – original draft; writing – review and editing; project administration. OK: Data curation; software; visualization.

OL: Data curation; validation.

JD: Funding acquisition, writing – review and editing.

AT: Conceptualization; funding acquisition; writing – review and editing.

MC: Conceptualization; funding acquisition; supervision; writing – review and editing.

MD: Conceptualization; investigation; writing – original draft; writing – review and editing; supervision and study administration.

